# Recombinant Glycoprotein-Based Immunization Produces Functional Anti-Rabies IgY Antibodies in Chickens that Neutralize Divergent Lyssavirus Strains

**DOI:** 10.64898/2026.12.24.776723

**Authors:** Batchu Sai Rishab, Akansha Banerjee, Ashok Bhosale, Debasis Nayak

## Abstract

Rabies is a lethal zoonotic disease caused by the rabies virus that kills an estimated 60,000 people each year globally. The combination of vaccination and rabies immunoglobulin (RIG) is the foundation of post-exposure prophylaxis (PEP) to combat the infection; however, the high cost, limited availability, and risk of hypersensitivity reactions associated with RIG highlight the need for alternative antibody sources. This study evaluated rabies-neutralizing immunoglobulin Y (IgY) obtained from the eggs of hens immunized with recombinant rabies virus glycoprotein. The rabies glycoprotein was expressed in HEK-293T cells using a mammalian expression vector with a cassette that secreted the protein into the culture medium. For the immunization, eighteen White Leghorn hens were divided into three groups: vaccine, recombinant protein, and negative control. Birds were given three booster doses after their initial vaccination. The IgY antibodies were isolated from egg yolks using the PEG-6000 precipitation technique and were analyzed using SDS-PAGE and Western blotting. Total yolk IgY concentrations increased following the second booster dose, reaching 13.3 mg per 4 mL of egg yolk; a comparable rise was also recorded in the non-immunized control group, indicating that this measure reflects total rather than antigen-specific IgY. Antibody function was verified by RFFIT against the CVS-11 rabies virus strain, which confirmed virus neutralization by IgY, albeit at a substantially lower specific activity than the commercial monoclonal antibody used as the reference standard. Further, a neutralization assay was performed using VSV pseudotyped Rabies virus. Pseudoviruses bearing the glycoproteins of different lyssavirus strains were generated, and IgY neutralized every pseudotype tested. Notably, IgY also neutralized the European Bat Lyssavirus (EBLV) pseudotype, which the reference monoclonal antibody did not, although this required high IgY concentrations. These findings demonstrate that recombinant rabies glycoprotein can elicit a rabies-specific neutralizing IgY antibody response, suggesting its potential as an efficient antigen source for the synthesis of rabies immunoglobulin for possible therapeutic purposes as well as diagnostic applications.

**Graphical Abstract:** 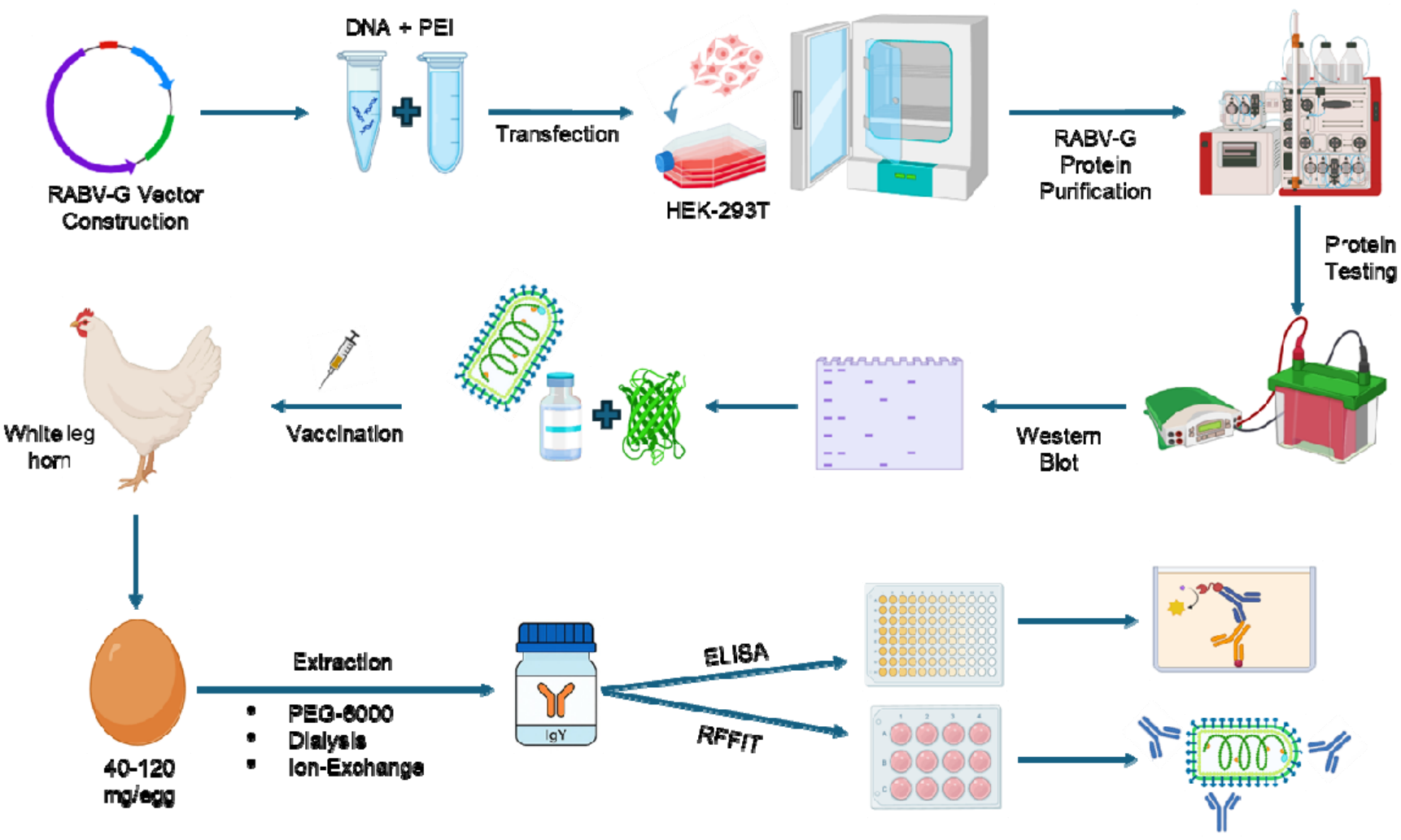

## 1. Introduction

The rabies virus, a neurotropic pathogen within the Lyssavirus genus of the Rhabdoviridae family, is the etiologic agent of rabies, a universally fatal zoonotic encephalitis. Upon invasion of the central nervous system, the virus induces a clinical course characterized by near 100% mortality (Chen et al. 2025). This virus is a significant public health concern due to its high mortality rate, absence of targeted antiviral therapies, and widespread global distribution. The disease is endemic on all continents except Antarctica, and Australia remains free of classical rabies virus, with a particularly heavy burden in Asia and Africa. Annually, rabies causes over 60,000 human deaths worldwide, while approximately 15 million individuals undergo rabies post-exposure prophylaxis (PEP). According to the WHO, an estimated $8.6 billion is spent annually on rabies worldwide, which includes lost lives and livelihoods, medical expenses and related expenditures, and unmeasured psychological suffering. In India alone, rabies is responsible for an estimated 20,000 fatalities each year, primarily resulting from bites by rabid dogs. Rabies ranks sixth among infectious diseases in terms of global mortality (Samad et al. 2024; Singh et al. 2017).

The only effective method for preventing rabies after exposure is postexposure prophylaxis (PEP), which includes urgent wound cleaning, active immunization with rabies vaccines, and passive immunization with rabies immunoglobulins (RIGs). While RIGs offer rapid passive protection by neutralizing the virus locally at the wound site before vaccine-induced immunity develops, active immunization gradually produces virus-neutralizing antibodies. Even after high-risk exposures, clinical and epidemiological research has repeatedly shown that prompt and correctly administered PEP is highly effective in preventing rabies.

Clinical diagnosis of rabies remains challenging due to the non-specific nature of early symptoms, often leading to diagnostic uncertainty in infected individuals. Molecular detection of Rabies virus employs polymerase chain reaction (PCR) detection of Nucleoprotein and Glycoprotein gene sequences. For post-mortem confirmation, Direct Fluorescent Antibody Test (DFAT) remains the gold-standard approach for definitive diagnosis, because it detects rabies virus antigen in brain smears or tissue impressions with high sensitivity and specificity. For serological assessment, the rapid fluorescent focus inhibition test (RFFIT) is the gold standard virus-neutralization assay recommended by WHO and ACIP for measuring rabies virus-neutralizing antibodies in animal or human sera. Because neutralizing antibody levels serve as a surrogate marker of protective immunity, RFFIT is widely used to evaluate vaccine immunogenicity and monitor post-exposure prophylaxis. Both DFAT and RFFIT rely on high quality antibodies for accurate detection. Despite these challenges, rabies is a preventable disease. Pre-exposure vaccination is strongly recommended for high-risk populations, while post-exposure prophylaxis relies on the combined administration of rabies vaccine and virus-neutralizing antibodies to effectively prevent disease progression (Centoamore et al. 2020).

Two products are currently available for passive immunization: equine rabies immunoglobulin (ERIG) and human rabies immunoglobulin (HRIG). Human immunoglobulin (hRIG) is expensive and generally not available in poor rabies-endemic countries. The equine product is now increasingly available in many canine endemic countries. Because ERIG is a heterologous serum made from hyperimmunized horses, patients may experience hypersensitivity reactions. IgE-mediated immediate reactions to ERIG can occur and may progress to anaphylaxis. It is not advised to do a skin test before administering the entire dose of ERIG, and immunoglobulin should be administered to all category 3 exposures regardless of the test dose outcome. (Bharti et al. 2017)

In view of these limitations, immunoglobulin Y (IgY) antibodies derived from birds, particularly laying hens, represent a possible substitute (Krishnan et al. 2025). IgY is the predominant immunoglobulin in avian serum; it accumulates in the egg yolk and is transferred to the progeny. Compared to typical mammalian-derived antibodies, it has a number of advantages, including being a functional equivalent of IgG, being inexpensive, being easy to extract, having non-invasive harvesting, producing high amounts of antibodies, and lacking cross-reactivity with the mammalian immune system (Criste et al. 2020). Recently, a lot of advancements have been made in the extraction and purification of the IgY antibodies from the egg yolk. Among several methods of extraction, the modified PEG-6000 precipitation method was found to be the best among different methods like caprylic acid and ammonium sulphate precipitation (Kerdput et al. 2025). Although several studies have reported production of anti-rabies IgY antibodies using whole virus antigens or recombinant proteins, a direct comparison of neutralizing IgY responses induced by recombinant rabies glycoprotein and inactivated rabies vaccine has not been previously reported. In the present study, we therefore generated IgY antibodies with neutralizing activity against a panel of lyssavirus glycoproteins, with potential application both as a passive immunotherapeutic and as an economical diagnostic reagent.

## 2. Materials and Methods

### 2.1 Gene sequence and Vector

Rabies glycoprotein is a type 1 membrane glycoprotein of 524 amino acids that is divided into three regions: endodomain, transmembrane, and ectodomain. For the expression of the rabies glycoprotein ectodomain (439 AA), the Pasteur strain PV11 was selected. To increase its secretion into the cell culture media, the native glycoprotein signal peptide was replaced with the CD33 signal peptide. To optimize protein production, folding and detection, a Kozak sequence, a linker and a FLAG tag were introduced at the N-terminus. Additionally, a 6x polyhistidine tag was inserted at the C-terminus to permit purification by IMAC **Figure 1**. The Pasteur strain (PV11) virus sequence was provided by the Laboratory of Virology and Viral Immunology, IISER Bhopal, and the vector carrying this construct was procured from Sino Biological (USA).

**Fig 1.**
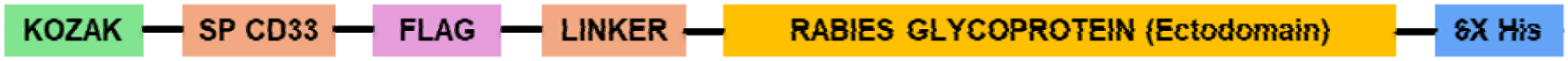
Rabies Glycoprotein gene construction. The RABV G, excluding the transmembrane domain and the cytoplasmic domain was cloned in a mammalian expression plasmid with a Signal peptide from CD33 gene sequence along with Flag tag at the N-terminal and 6xHis tag at the C-terminal.

### 2.2 Construct confirmation

The restriction enzymes *Eco*RI and *Hin*dIII were used to digest the purchased pCAG plasmid construct in order to confirm release of the insert, which was assessed by agarose gel electrophoresis. The verified vector was transformed into DH5α competent cells and the plasmid was prepared at midi-prep scale.

### 2.3 Protein expression

The expression studies in HEK-293T cells were performed using Opti-MEM medium (Thermo Fisher Scientific, MA, USA). Because this medium has a low protein content and contains no FBS, it is well suited to downstream purification of the secreted glycoprotein. Polyethyleneimine (Invitrogen, USA) was used to transfect the vector DNA into the cells. Before being harvested, the transfected mammalian cells were cultivated for 2 days at 37°C and 5% CO_2_. During harvesting, the cell culture medium (Opti-MEM) was collected, and the cells were scraped and harvested for further analysis. The obtained cells and medium were subjected to western blotting employing monoclonal antibodies specific to the rabies virus in order to verify protein production and secretion from the cells.

### 2.4 Protein precipitation and dialysis

Ammonium sulfate precipitation was used to concentrate the secreted rabies glycoprotein in the collected Opti-MEM culture medium. To preferentially precipitate the target protein, fractional precipitation was carried out within the 10–50% ammonium sulfate saturation range. Following the addition of ammonium sulfate, the mixture was gently stirred and allowed to fully precipitate the proteins. Following centrifugation, the precipitated proteins were collected. The pellet obtained at 40% saturation was then subjected to SDS-PAGE analysis to assess the protein profile, and Western blotting was carried out using monoclonal antibodies specific to the rabies virus to verify the presence of the target protein.

The pellet was thoroughly resuspended in phosphate-buffered saline (PBS, pH 7.2) after the desired protein was verified. After that, the resuspended protein solution was dialyzed against PBS overnight in order to eliminate any remaining ammonium sulfate and other small molecules while also allowing the protein to gradually refold and stabilize.

### 2.5 Experimental Birds

To assess the quantity and quality of rabies-specific IgY antibodies produced in White Leghorn birds (28 weeks old) after vaccination, a longitudinal immunization study was carried out. An a priori power analysis was performed using G*Power to estimate the minimum required sample size (n = 6 per group), assuming a large effect size (f = 0.75), a significance level of α = 0.05 and a statistical power (1−β) of 0.80. Accordingly, a total of 18 birds were included in 3 groups (vaccine, recombinant protein, and control), each with 6 birds (Table 1).

**Table-1.** Grouping of birds.

| **S. No** | **GROUP** | **VACCINE DETAIL** | **N** |
|---|---|---|---|
| 1. | Group-I (Vaccine-V) | Nobivac Rabies, MSD (Strain: PV11) | 6 |
| 2. | Group-II(Protein-P) | Recombinant rabies glycoprotein. | 6 |
| 3. | Group-III (Negative-N) | Negative control without any antigen. | 6 |

All experimental procedures involving birds in this work adhered to the standards and guidelines for the handling of experimental animals. The protocol was reviewed and approved by the Institutional Animal Ethics Committee (IAEC), College of Veterinary and Animal Sciences, Udgir (approval number XIII/25, dated 18 July 2025).

### 2.6 Vaccine preparation and immunization of the birds

Vaccine formulation was carried out using Freund’s complete and incomplete adjuvants. The vaccine group received a commercially available vaccine, while for the protein group each dose, containing 10 µg of protein, was prepared at a 1:1 adjuvant-to-antigen ratio to form a water-in-oil emulsion. Thorough and gentle mixing was carried out until a uniform milky-white emulsion was obtained. Emulsion stability and proper mixing were confirmed by the water drop test.

The birds were immunized at the age of 29 weeks. A total volume of 0.5 mL was administered intramuscularly to each hen, divided between the two pectoral muscles. The protein group received 10 μg of recombinant glycoprotein; the vaccination group received 0.5 ml of the rabies vaccine Nobivac® (Merck Animal Health, NJ, USA), and the negative control group received 0.5 ml of normal saline. One priming dose and three booster doses were administered to each bird at predetermined intervals (Table 2). Each bird’s wing vein was used to draw 0.5–1 mL of blood both before and after vaccination. After being separated, the serum was kept at -20°C. Eggs were collected every day and stored at 4-6 °C until antibodies were extracted.

**Table-2.** Vaccination details of the experiment.

| **S.No** | **Group** | **Site of vaccination** | **Dose/Bird** | **Vaccination** |  |  |  |
|---|---|---|---|---|---|---|---|
| 1. | Grp-I<br>Vaccine(V) | I/M (pectoral muscle) | 0.5ml | 0 | 7<sup>th</sup> | 14<sup>th</sup> | 28<sup>th</sup> |
| 2. | Grp-II<br>Protein(P) | I/M (pectoral muscle) | 0.5ml 10ug-protein | 0 | 7<sup>th</sup> | 14<sup>th</sup> | 28<sup>th</sup> |
| 3. | Grp-III<br>Negative(N) | I/M (pectoral muscle) | 0.5ml NS | 0 | 7<sup>th</sup> | 14<sup>th</sup> | 28<sup>th</sup> |

### 2.7 Antibody extraction and purification

The extraction of the IgY was performed using the PEG-6000 based precipitation method. (Madera-Contreras et al. 2022) Fresh post-immunization eggs were cleaned, the yolk was separated and any residual egg white was removed. After recording the yolk volume (V1), it was diluted with twice as much PBS (pH 7.2) and carefully mixed (V2). After adding PEG-6000 to a final concentration of 3.5% (w/v), the mixture was vortexed, shaken, and centrifuged for 15 minutes at 3,500 rpm. The filtrate (V3) was obtained by collecting and filtering the aqueous IgY-containing layer following phase separation. At final concentrations of 8.5% and 12% (w/v), the filtrate was sequentially precipitated with PEG-6000 using centrifugation, shaking, and vortexing at each stage. Finally the pellet was dissolved in 2.4 mL of PBS, aliquoted and stored at -20 °C.

### 2.8 IgY assessment

#### Sodium dodecyl sulfate-polyacrylamide gel electrophoresis (SDS-PAGE)

SDS-PAGE of the samples was carried out using both reducing and non-reducing methods. Five micrograms of each sample were loaded and separated using a 12% polyacrylamide gel. Five microliters of the pre-stained protein ladder (Bio-Rad, USA) were used as a reference. The protein bands were stained with Coomassie brilliant blue R-250 for an hour. Visualization was performed after de-staining of the gel.

#### Western blot analysis

The protein bands that were separated using SDS-PAGE were subjected to Western blot analysis. After the proteins were transferred to the nitrocellulose membrane, they were blocked with 5% skim milk for 1 h at room temperature and then washed repeatedly with TBST. After blocking, the membranes were incubated with HRP-conjugated goat anti-chicken IgY H&L (1:4,000; Invitrogen) overnight at 4 °C to detect the presence of chicken IgY. After washing the membrane with the TBST buffer, the TMB substrate was added to visualize the antibody bands

### 2.9 Protein Concentration Estimation

SDS-PAGE and spectrophotometric analysis were used to quantify the purified samples by comparing them with established bovine serum albumin (BSA) standards. The purified samples were put onto the SDS-PAGE gel alongside BSA standards that ranged from 1 to 10 µg per 5 µL. The estimated protein concentration was determined by visually comparing the intensity of the protein bands from the samples with the BSA standard bands following electrophoresis and staining. The protein concentration of the purified samples was determined using a Nanodrop spectrophotometer by measuring the absorbance at 280 nm (A280) in addition to gel-based quantification. The Nanodrop readings provided a rapid quantitative estimate and were used to corroborate the gel-based estimation.

### 2.10 Enzyme-linked immunosorbent assay (ELISA)

The extracted Ig-Y samples were utilized in an indirect ELISA to determine the sample’s functionality, titre, and OD values. Each well received 100 µL of inactivated rabies antigen (100 ng) prepared in 1X coating buffer (pH 9.6), which was then incubated at 4 °C overnight. After discarding the antigen solution without affecting the coating, 200 µL of PBST wash buffer was used to wash the wells. Each well was blocked by adding 100 µL of 5% BSA and incubated for two hours at 37 °C. Following the removal of the blocking solution, the wells were washed three times with PBST.

Next, 100 µL of serially diluted antibody samples made in PBST were added to each well. Two microliters of the 1 mg/ml concentration of the sample were mixed with 198 microliters of diluent to provide an initial dilution of 1:100. After one to two hours of incubation at 37 °C, the plate was cleaned five times with PBST. Each well was then filled with 100 µL of HRP tagged Goat anti-chicken IgY secondary antibody (1:4000 dilution) from Invitrogen® and incubated for one hour at 37 °C. Following five PBST washes, 100 µL of TMB substrate was added, and the mixture was incubated for 20 minutes. The optical density (OD) was measured at 450 nm after 100 µL of stop solution was added to halt the process.

### 2.11 Rapid Fluorescent Focus Inhibition Test (RFFIT)

The Rapid Fluorescent Focus Inhibition Test (RFFIT) was used to assess the neutralizing activity of anti-rabies IgY antibodies. Rabishield® (100 IU), a human anti-rabies monoclonal antibody, was used as the reference standard, and antibody samples (1 mg/mL) were serially diluted five-fold to a final dilution of 1:15,625. Equal volumes of diluted antibody and rabies virus (1,000 infectious units per well) were combined and incubated for 1 h at 37 °C to allow neutralization. A virus-only control without antibody was included to represent 100% infection.

After that, BHK-21 cell monolayers on 24-well plates were exposed to the antibody–virus mixes, which were then incubated for 22hrs. Following cell fixation, fluorescent antibodies specific to the rabies nucleoprotein (rabbit anti-RABV N-FITC antibody) were incubated for 2 hours. After washing the wells with PBS, fluorescent foci were examined under a fluorescence microscope. Neutralizing antibody titres were defined as the highest antibody dilution that reduced focus formation by 50%. The Rabishield 100 IU reference standard was used to compare the results, which were then represented in international units (IU). The Reed–Muench method, which derives the 50% neutralization endpoint from the proportion of infected wells across the dilution series, was used to define neutralization.

### 2.12 Antibody neutralization assay with different Rabies Pseudotyped virus

Recombinant vesicular stomatitis virus particles deficient in the envelope glycoprotein gene (VSV-G) and encoding a Teal Fluorescent Protein (TFP) reporter marker were used to generate rabies virus glycoprotein (RABV-G) pseudotyped viruses. Four distinct glycoproteins from different strains of lyssaviruses were utilized for pseudotyping: Pasteur virus (PV), Challenge Virus Standard 11 (CVS-11), Street Alabama Dufferin-9 (SRV-9), and European Bat Lyssavirus (EBLV). The respective glycoproteins were expressed on the VSV-G backbone to produce the functional pseudotyped rabies virus.

For neutralization of the pseudotyped viruses, IgY antibody samples (1 mg/mL) were serially diluted five-fold to a final dilution of 1:15,625 and incubated with the virus at 37 °C for 1 h. The Antibody-virus mixture was added on top of BHK-21 cell monolayer in a 48 well plate and incubated overnight at 37 °C in a CO2 incubator. On the following day, cells were examined for TFP fluorescence. For control, viruses without any antibody were added to the cells, which showed maximum fluorescence. Rabishield® (100 IU) was used as a reference antibody standard to compare with the IgY antibodies.

### 2.13 Neutralisation-Based Antibody Binning Assay

To evaluate the competitive binding of the IgY antibody samples against Rabies virus, a pseudovirus-based antibody binning assay was performed. Rabies pseudotyped virus particles were pre-incubated with a constant concentration of Rabishield®. To this antibody-virus mixture, increasing concentrations of the test IgY antibody samples were added to a fixed final volume. The antibody-virus mixture was then incubated at 37 °C for 1 h to allow antibody binding to the viral glycoprotein.

Following incubation, the virus-antibody complexes were inoculated onto a monolayer of BHK-21 cells seeded in a 96-well culture plate. The plates were incubated overnight at 37 °C in a CO2 incubator. The cells were examined under a fluorescence microscope to evaluate the presence or absence of viral infection, quantified by reporter fluorescence expression.

### 2.14 Rhodamine tagging

For studying the binding of the virus with the IgY antibodies, IgY was tagged with Thermo Scientific™ NHS-Rhodamine. 1mL of a 1mg/mL solution of IgY was prepared in PBS and a calculated amount of NHS-Rhodamine was added based on the manufacturer’s instructions. The reaction mix was incubated on ice for 2 hours. Non-reacted NHS-Rhodamine was removed by dialysis. An SDS gel electrophoresis was performed to verify the absence of any remaining dye that may hinder the binding assay

## 3. Results

### 3.1 Construct confirmation

To confirm that the insert was present and released correctly, restriction enzyme digestion with EcoRI and HindIII was applied to the resultant pCAG-Rabies plasmid construct. Agarose gel electrophoresis analysis of the digested products showed the anticipated fragment of about 1500 bp, indicating the successful presence and proper insertion of the rabies glycoprotein gene within the plasmid construct.

The recombinant plasmid was transferred into DH5α competent Escherichia coli cells for plasmid propagation after confirmation. Following the cultivation of positive transformants, a Midi prep-scale plasmid extraction was carried out to produce adequate amounts of the purified plasmid DNA for later uses, such as transfection experiments.

### 3.2 Protein expression & confirmation

The expression of the recombinant rabies virus glycoprotein, which was designed to be secreted into the extracellular medium, was achieved using polyethyleneimine (PEI)-mediated transfection. The pCAG-Rabies expression vector was transiently transfected and the transfection efficiency was monitored by utilizing the pCAG-TFP plasmid as a positive control. To improve the transfection conditions, various DNA:PEI ratios (1:3, 1:4, and 1:5) were assessed. Among the analyzed ratios, the 1:5 DNA:PEI ratio gave the highest transfection efficiency and was therefore used for all subsequent experiments.

The culture supernatant comprising Opti-MEM medium was obtained after transfection in order to measure the recombinant glycoprotein secretion. Protein expression was analysed by Western blotting using rabies virus–specific monoclonal antibodies **Fig 2**. Detection of the recombinant glycoprotein in both the cell pellet fraction and the culture supernatant indicated that the target protein was expressed and secreted.

**Fig 2.**
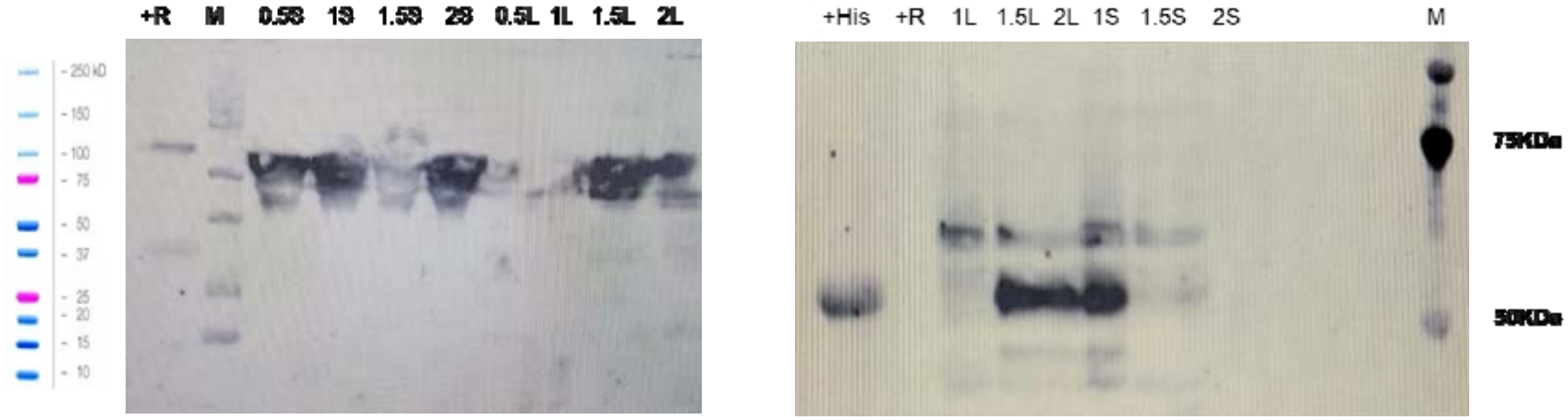
Expression and purification of Rabies Glycoprotein from mammalian cells. Western blot for supernatants(S) and cell lysate(L) of G protein expressed in HEK 293 cells: The G protein band was detected by A) anti-RABV-G mAb and B) anti-His tag Ab. The molecular weight marker (kDa) of each band was annotated as appropriate. 0.5,1, 1.5, 2 micrograms of DNA were used to transfect the cells for protein production. +R: RABV virus particles, +His: His tag positive control protein, M: Marker, 62kDa: Rabies control, 53kDa: Rabies ectodomain, 52kda: His-tag control

### 3.3 Protein Expression Kinetics

A kinetic study of protein expression was carried out once the recombinant plasmid design was confirmed in order to identify the ideal time point for maximum recombinant glycoprotein production. Under ideal circumstances, transient transfection was performed, and the transfected cells were kept for a total of 120 hours. To maintain optimal nutrient levels and track protein release over time, 1 mL of culture media was replaced every 24 hours, and the collected samples were analyzed using Western blot and protein quantification. The recombinant glycoprotein started to show up in the culture supernatant about 24 hours after transfection. Protein levels rose steadily from 0.6 µg/mL to 2.4 µg/mL of medium up to the fourth day after transfection, after which they fell to 1.2 µg/mL, most likely reflecting over-confluency and reduced cell viability at later time points. On the basis of these findings, a DNA:PEI ratio of 1:5 and a 48-hour harvest were adopted as the routine conditions for recombinant rabies glycoprotein production. After finalizing the conditions, numerous rounds of transfection yielded 260 µg of protein from 150 ml of Opti-MEM media. Protein was subsequently concentrated using ultrafiltration and separated via ammonium sulphate precipitation.

### 3.4 Protein concentration & precipitation

Following large-scale transfection, the protein-containing Opti-MEM media was subjected to concentration using centrifugal ultrafiltration devices with a 30 kDa molecular weight cut-off (Amicon® Ultra filters). This step was performed to reduce the sample volume and increase the concentration of the recombinant rabies glycoprotein. The concentrated protein sample was subsequently collected from the retentate and stored at 4°C.

Ammonium sulfate precipitation technique was employed as a preliminary purification method. This approach was chosen because it is simple and effective in concentrating extracellular proteins from cell culture supernatants. Initial investigations were conducted with small volume media samples to establish the appropriate precipitation conditions, and the obtained culture supernatant was gradually saturated with ammonium sulfate ranging from 10% to 50%. Across the range tested, the 40% fraction displayed a distinct protein band at 50 kDa on SDS-PAGE, which was later verified by western blotting with rabies glycoprotein monoclonal antibodies. The protein pellet obtained from the 40% saturation fraction was properly resuspended, and the pellet dissolved easily in phosphate-buffered saline (PBS pH 7.2).

### 3.5 Protein dialysis

The resuspended protein pellet underwent dialysis for buffer exchange and protein refolding. Briefly, 1 mL of the concentrated protein solution was placed into a dialysis membrane and dialyzed overnight against phosphate-buffered saline (PBS, pH 7.2) with steady stirring at 4 °C. This process helped to remove remaining ammonium sulphate salts and aid in the proper refolding of the recombinant protein. After dialysis, the protein solution was carefully collected from the membrane, aliquoted and stored at -20°C for future usage.

### 3.6 Immunization

The expressed recombinant protein was purified and used for immunization in the protein group, while a commercially available rabies vaccine (Nobivac Rabies, MSD) served as the positive control. Chickens in the negative control group received an equivalent volume of normal saline. Vaccinations were performed during evening hours to minimize stress, as recommended in avian immunization practices, and daily monitoring confirmed consistent egg laying throughout the study period. A total volume of 0.5 mL was administered intramuscularly and distributed across multiple injection sites to enhance immune stimulation, a strategy previously shown to improve antibody production in chickens.

### 3.7 Antibody extraction and quality analysis

Following daily egg collection, IgY antibodies were successfully extracted from the harvested eggs using the PEG-6000 precipitation approach at room temperature **Fig 3**. This method proved to be efficient and reproducible, consistent with earlier reports highlighting its advantages for IgY recovery Madera-Contreras *et al*., (2022). IgY yield was comparatively low during the early part of the experiment, but increased consistently after the second immunization and remained stable following the fourth. Concentrations were determined from 4 mL of yolk, and a single egg typically yields 7–10 mL of yolk. Table 3 reports total yolk IgY; because a comparable increase was also seen in the non-immunized control group, these values reflect total rather than antigen-specific IgY, which was assessed separately by ELISA.

**Fig 3.**
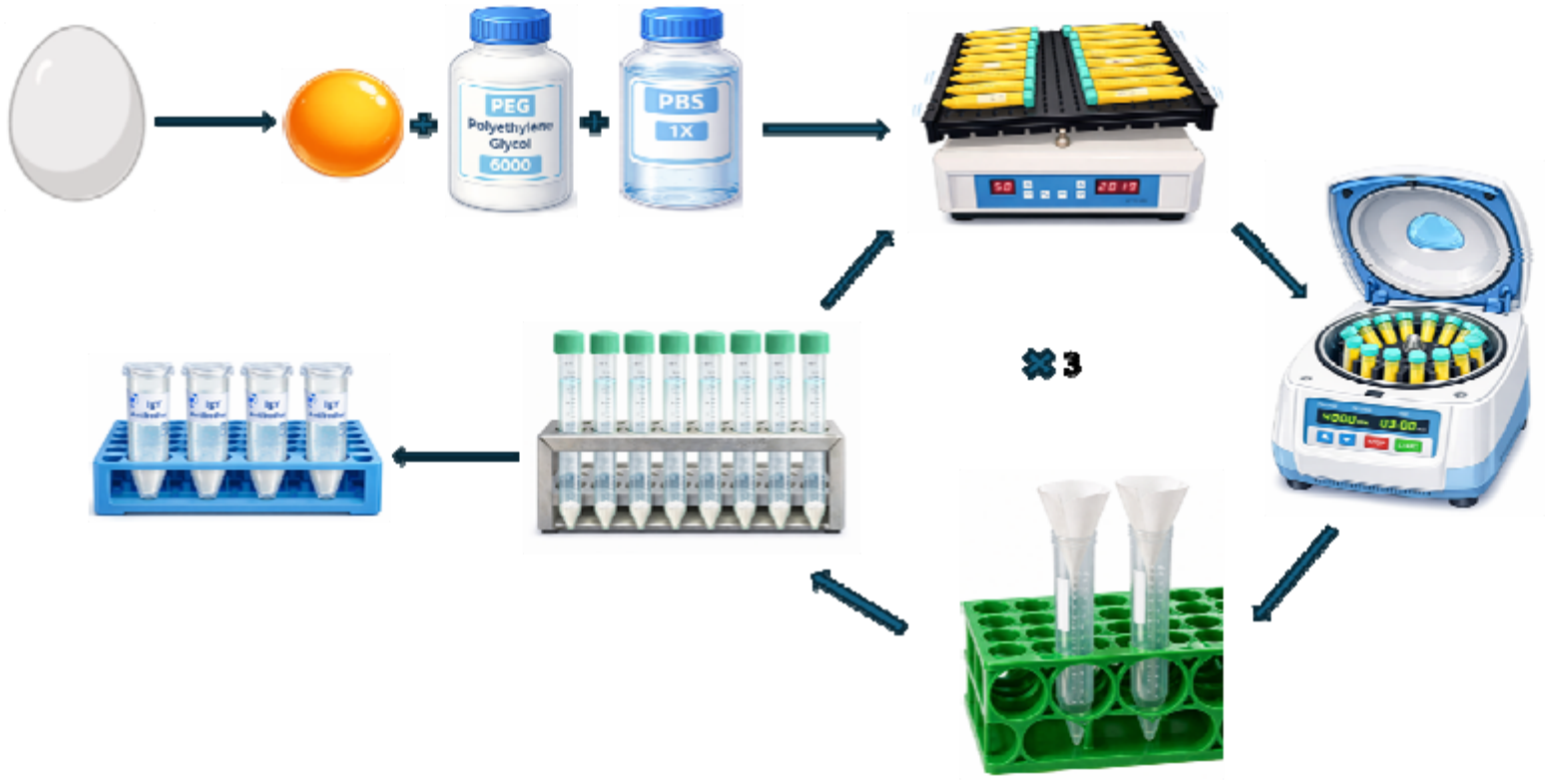
Workflow for IgY Antibody Extraction from Egg Yolk using PEG-6000. The egg yolk was separated from the egg white and diluted with twice as much PBS and carefully mixed. PEG-6000 was added to a final concentration of 3.5% (w/v), the mixture was vortexed, shaken, and centrifuged for 15 minutes at 3,500 rpm. The filtrate was obtained by collecting and filtering the aqueous IgY-containing layer following phase separation. This process was repeated 2 more times by adding PEG-6000 final concentrations of 8.5% and 12% (w/v) respectively. The filtrate was sequentially precipitated with PEG-6000 using centrifugation, shaking, and vortexing at each stage. Finally the pellet was dissolved in PBS, aliquoted and stored at -20 °C

**Table-3.** PEG-6000 extracted IgY antibodies concentrations.

| **S.No** | **Group name** | **Ig-Y concentration per 4 ml of Yolk in milligrams** |  |  |  |  |
|  |  | **1<sup>st</sup> day** | **8<sup>th</sup> day** | **15<sup>th</sup> day** | **29<sup>th</sup> day** | **35<sup>th</sup> day** |
|---|---|---|---|---|---|---|
| 1. | Vaccine-V | 8.3mg | 10.9mg | 12.7mg | 13.1mg | 11.5mg |
| 2. | Protein-P | 7.4mg | 11.5mg | 12.2mg | 13.3mg | 12.9mg |
| 3. | Negative-N | 8.7mg | 8.2mg | 9.4mg | 10.8mg | 10.2mg |

Under reducing SDS-PAGE, aliquots were collected at multiple stages throughout the PEG-6000–based purification process. Reducing conditions cleaved the disulfide bonds, dissociating IgY into heavy (∼65 kDa) and light (∼25 kDa) chains. Distinct and well-resolved bands corresponding to the heavy and light chains were consistently observed, confirming the structural integrity. Furthermore, intact IgY antibodies, with an expected molecular weight of approximately 180 kDa, were clearly observed under non-reducing SDS-PAGE conditions without detectable contaminating proteins **Fig 4**. Western analysis of multiple independently extracted samples revealed uniform, well-defined bands at ∼180 kDa, with no visible impurities **Fig 5**.

**Fig 4.**
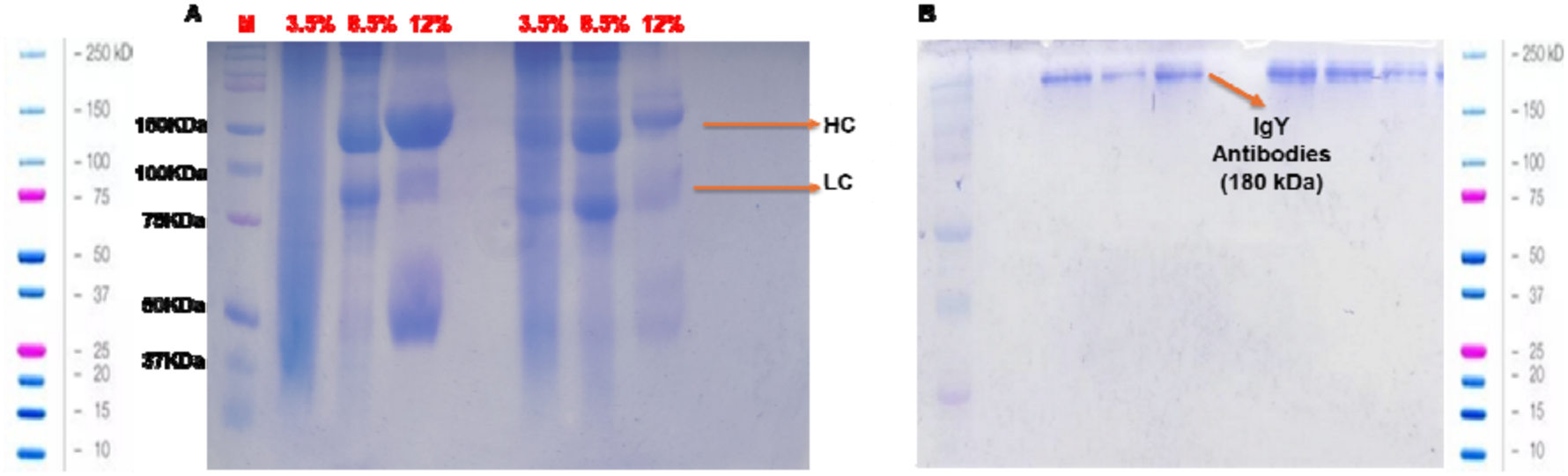
Purification of IgY antibodies from egg yolk. A) Reducing SDS-PAGE of IgY antibodies at different gel percentages, and B) non-reducing SDS-PAGE of IgY antibodies.

**Fig 5.**
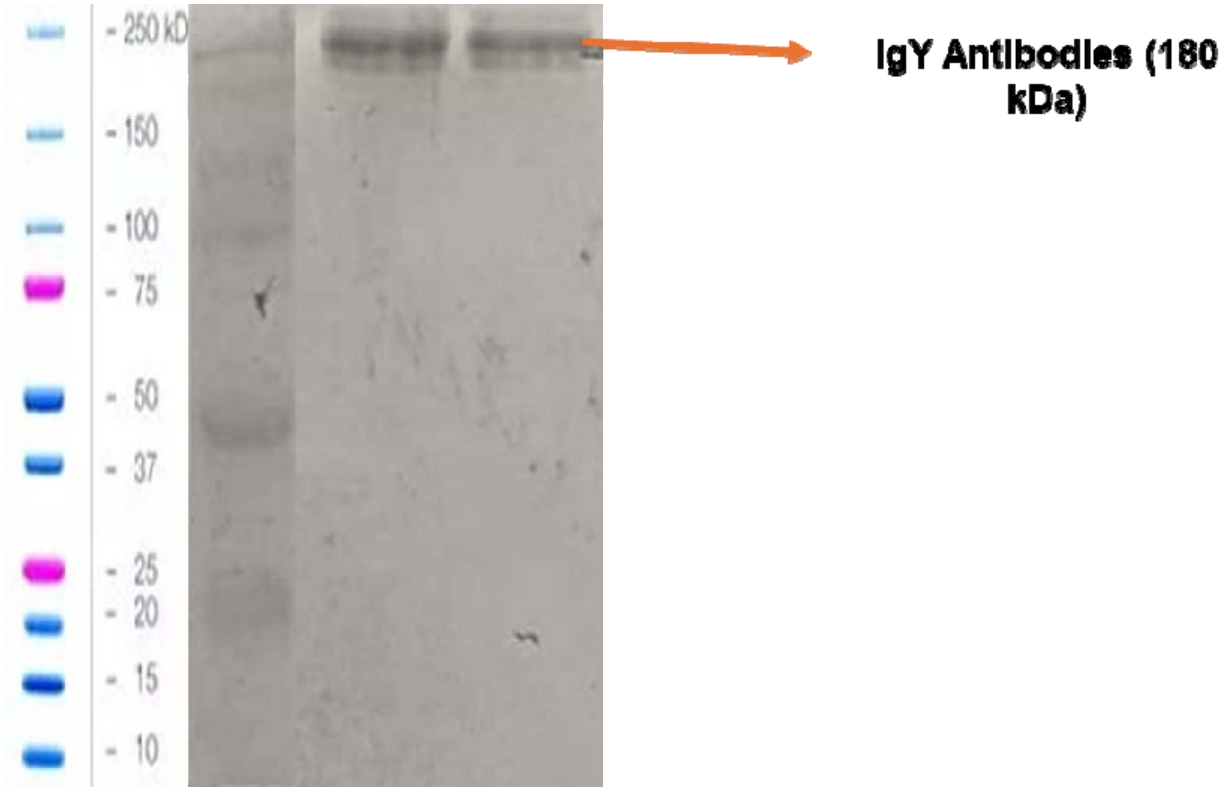
Western blotting confirmation of Ig-Y antibodies. Purified IgY were loaded on a non-reducing SDS gel the bands were then transferred onto a nitrocellulose membrane for western blot. After blocking with 5% skim milk, the membrane was incubated with 1:4000 diluted goat anti-chicken IgY H&L conjugated with HRP.

### 3.8 ELISA

Eggs were collected following vaccination and stored appropriately until antibody extraction. Each week, three eggs were chosen at random from each experimental group, and IgY antibodies were isolated from the yolk. The extracted antibodies were then measured using an indirect ELISA to detect antigen-specific antibody levels.

Analysis was done using the mean optical density (OD) readings from each group’s three eggs. After the initial booster shot, the data showed a steady rise in antibody titers, suggesting a robust humoral immune response **Table 4**. Antibody levels increased with consecutive boosters and peaked after the third booster dosage, followed by a modest drop the following week **Fig 6**. Consistently low OD values in the negative control group throughout the study confirmed assay specificity and the absence of antigen-specific antibody in non-immunized hens.

**Fig 6.**
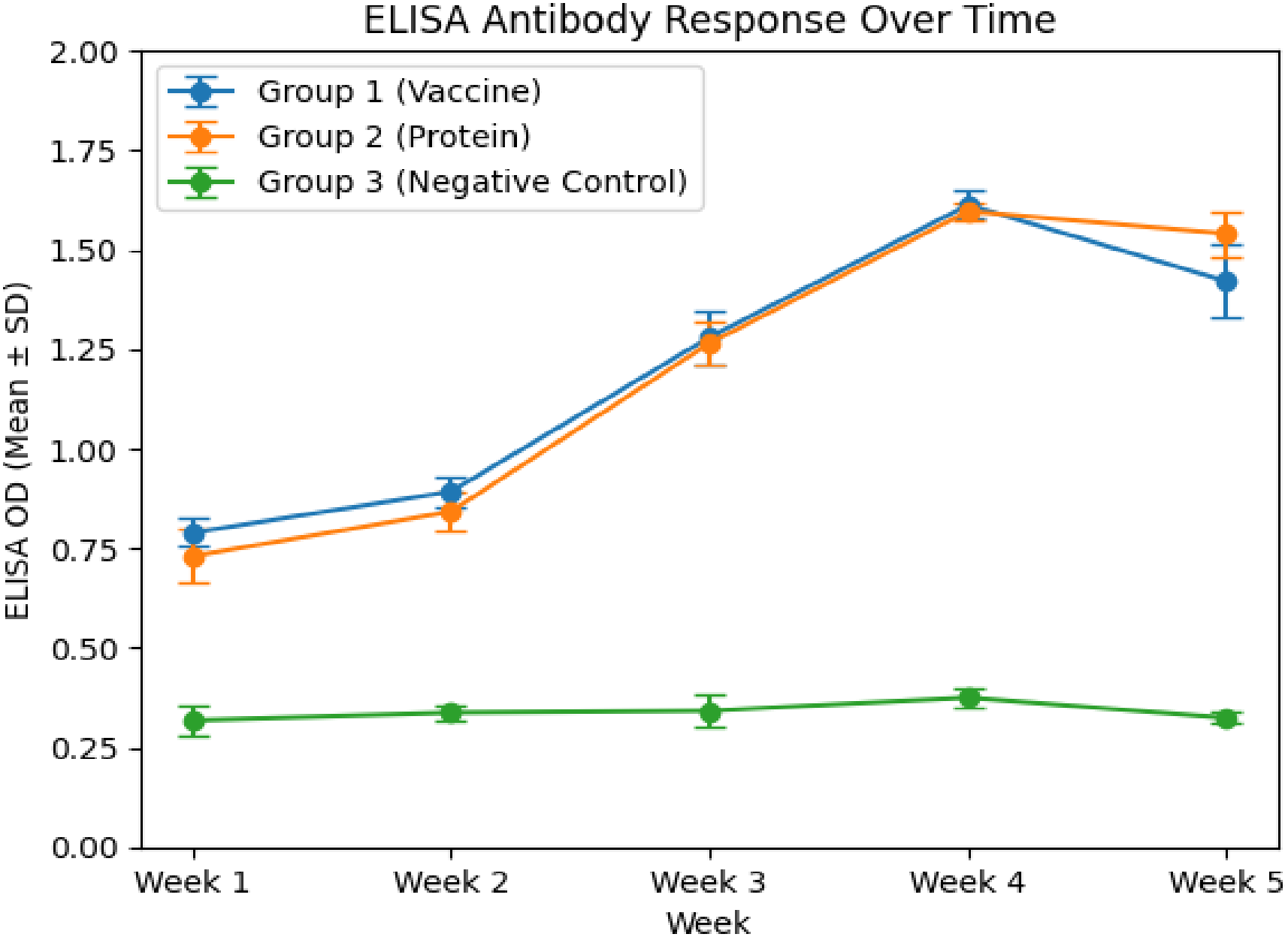
IgY antibody response using Indirect ELISA. Three eggs were selected at random from each experimental group (Vaccine, Protein and Negative control) and the IgY antibodies extracted from the egg yolk were tested for their binding with the Rabies antigen. Each well was coated with the inactivated rabies antigen. Then serially diluted IgY antibody solutions were added and Goat-Anti-chicken IgY-HRP secondary antibody was used. After adding the TMB substrate, the optical density (OD) was measured at 450 nm.

**Table-4.** ELISA weekly OD+SD values.

| **WEEK** | **GROUP-1<br>(VACCINE)** | **GROUP-2<br>(PROTEIN)** | **GROUP-3<br>(NEG- CONTROL)** |
|---|---|---|---|
| **Week 1** | 0.789 ± 0.035 | 0.730 ± 0.067 | 0.318 ± 0.036 |
| **Week 2** | 0.892 ± 0.036 | 0.842 ± 0.049 | 0.337 ± 0.020 |
| **Week 3** | 1.280 ± 0.067 | 1.265 ± 0.055 | 0.342 ± 0.038 |
| **Week 4** | 1.612 ± 0.035 | 1.596 ± 0.023 | 0.375 ± 0.026 |
| **Week 5** | 1.420 ± 0.092 | 1.540 ± 0.057 | 0.324 ± 0.014 |

### 3.9 RFFIT Assay

The neutralizing activity of anti-rabies IgY antibodies extracted from egg yolk was evaluated using the Rapid Fluorescent Focus Inhibition Test (RFFIT). The assay was performed using a standardized protocol, and neutralization potency was quantified relative to a reference standard (Rabishield, 100 IU), a human anti-rabies monoclonal antibody. Booster immunizations enhanced IgY neutralizing activity, with the protein-immunized group consistently outperforming the vaccine group after the second boost (day 21) and showing pronounced IU titre elevation post-third boost (day 28), while vaccine titers increased more modestly. **Table 5** RFFIT-derived neutralizing antibody titres were consistently higher for IgY from the protein-immunized (P-series) group than for IgY from the vaccine-immunized (V-series) group (Table 6; Figures 7 and 8). Because the P- and V-series values represent sequential sampling days from pooled eggs of each group rather than independent birds, these data are presented descriptively. A non-parametric Mann–Whitney U comparison of the two series returned p < 0.05, but this should be interpreted with caution given the non-independence of the sampling points and the fact that group identity is confounded with the booster time course. The mean neutralizing titre for the P-series was 2.07 ± 1.78 IU, whereas the V-series showed a substantially lower mean titre of 0.41 ± 0.33 IU. Consistent with this trend, the median IU value was higher in the P-series group (0.79 IU) than in the V-series group (0.16 IU).

**Fig 7.**
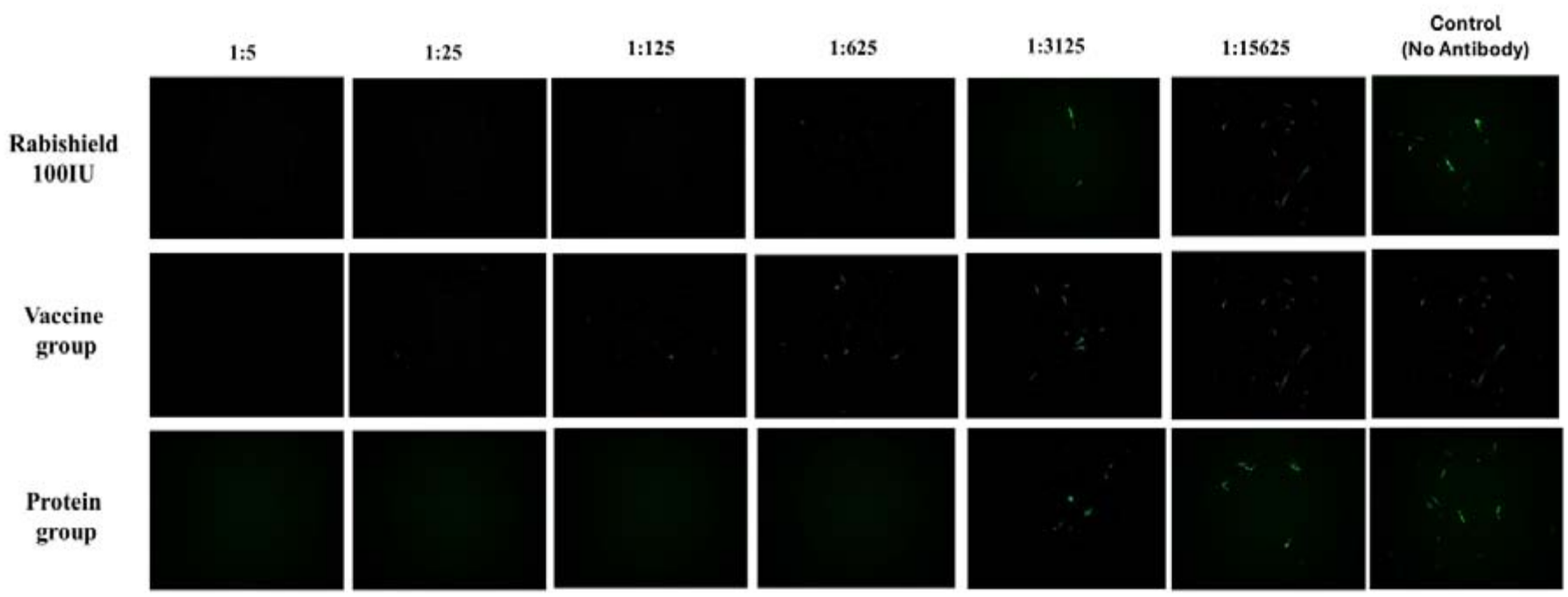
Rapid Fluorescent Focus Inhibition Test using CVS-11 virus and IgY samples. For a 48-well plate containing BHK-21 cells, 1000 viruses and serially diluted IgY (vaccine and protein groups) and Rabishield® were added. The following day, cells were fixed and permeabilized with 85% acetone. After PBS wash, Rabbit-Anti-RabN-FITC antibody was added and incubated for 2 hrs. After another wash with PBS, cells were observed under a fluorescent microscope.

**Fig 8.**
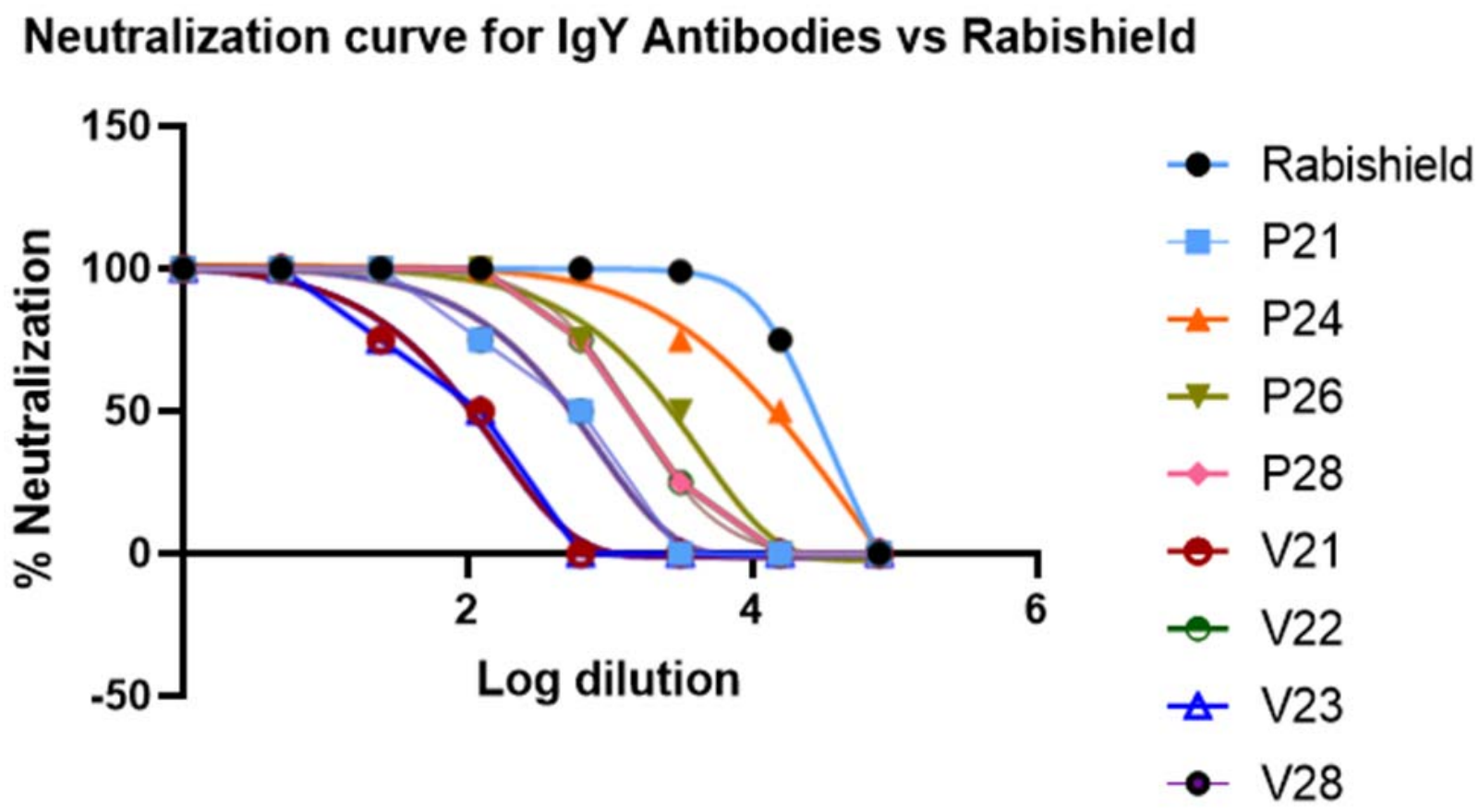
Neutralization curves for IgY antibodies and the human monoclonal antibody Rabishield®. To determine the ND50 of each IgY compared to a standard Rabies antibody, RFFIT was performed. The dilution at which virus infectivity is reduced by 50% relative to the virus control is taken as the ND50 value.

**Table-5.** IU values of the antibodies calculated using the Reed–Muench method.

| **Antibody** | **Endpoint dilution** | **IU/mg/ml (approx.)** |
|---|---|---|
| P22 | 617 | **0.79 IU** |
| P24 | 617 | **0.79 IU** |
| P26 | 617 | **0.79 IU** |
| P28 | 3,090 | **3.98 IU** |
| P30 | 3,090 | **3.98 IU** |
| V22 | 123 | **0.16 IU** |
| V24 | 123 | **0.16 IU** |
| V26 | 123 | **0.16 IU** |
| V28 | 617 | **0.79 IU** |
| V30 | 617 | **0.79 IU** |
| Rabishield | 77,624 | **100 IU** |

**Table-6.** Comparison of neutralizing antibody potency (IU) between protein and vaccine group.

| **Group** | **n** | **Mean IU ± SD** | **Median IU** |
|---|---|---|---|
| **Group P-antibodies** | 5 | 2.07 ± 1.78 | 0.79 |
| **Group V-antibodies** | 5 | 0.41 ± 0.33 | 0.16 |

### 3.10 Neutralization with different Rabies Pseudotyped virus

The Rabies glycoprotein pseudotyped virus was neutralized with IgY (Vaccine and protein group) and Rabishield as a control. Rabishield was able to neutralize all the strains of Rabies except European Bat Lyssavirus (EBLV). Interestingly, IgY antibodies of both vaccine and protein group were able to neutralize all the strains including EBLV, but only at quite a high concentration of IgY **Figure 9**. These results indicate that the IgY preparations neutralize glycoproteins from several divergent lyssavirus strains. A VSV-G-pseudotyped VSV-G-TFP control was included in parallel to confirm that neutralization was specific to the rabies glycoprotein and was not directed against the shared viral backbone.

**Fig 9.**
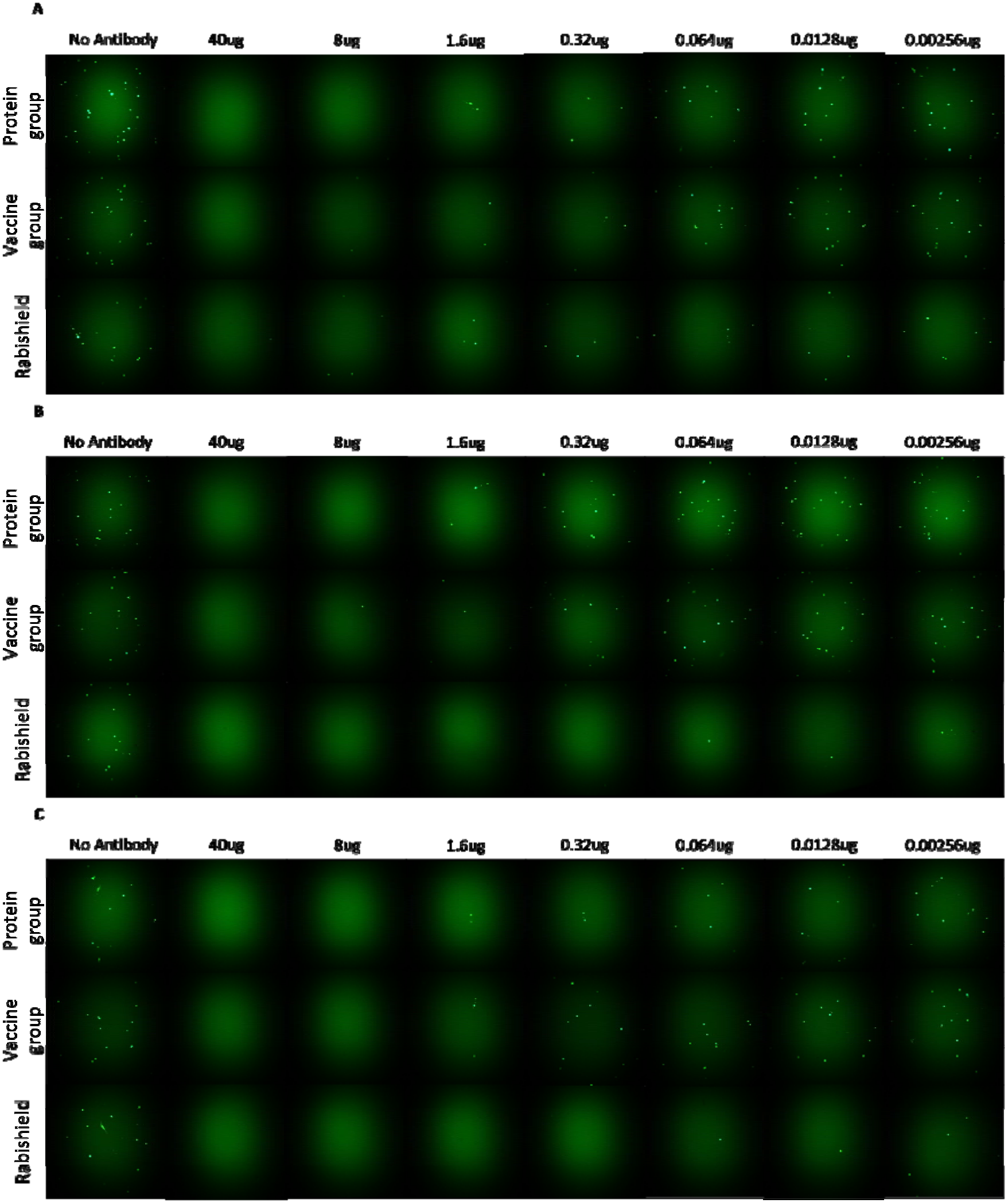
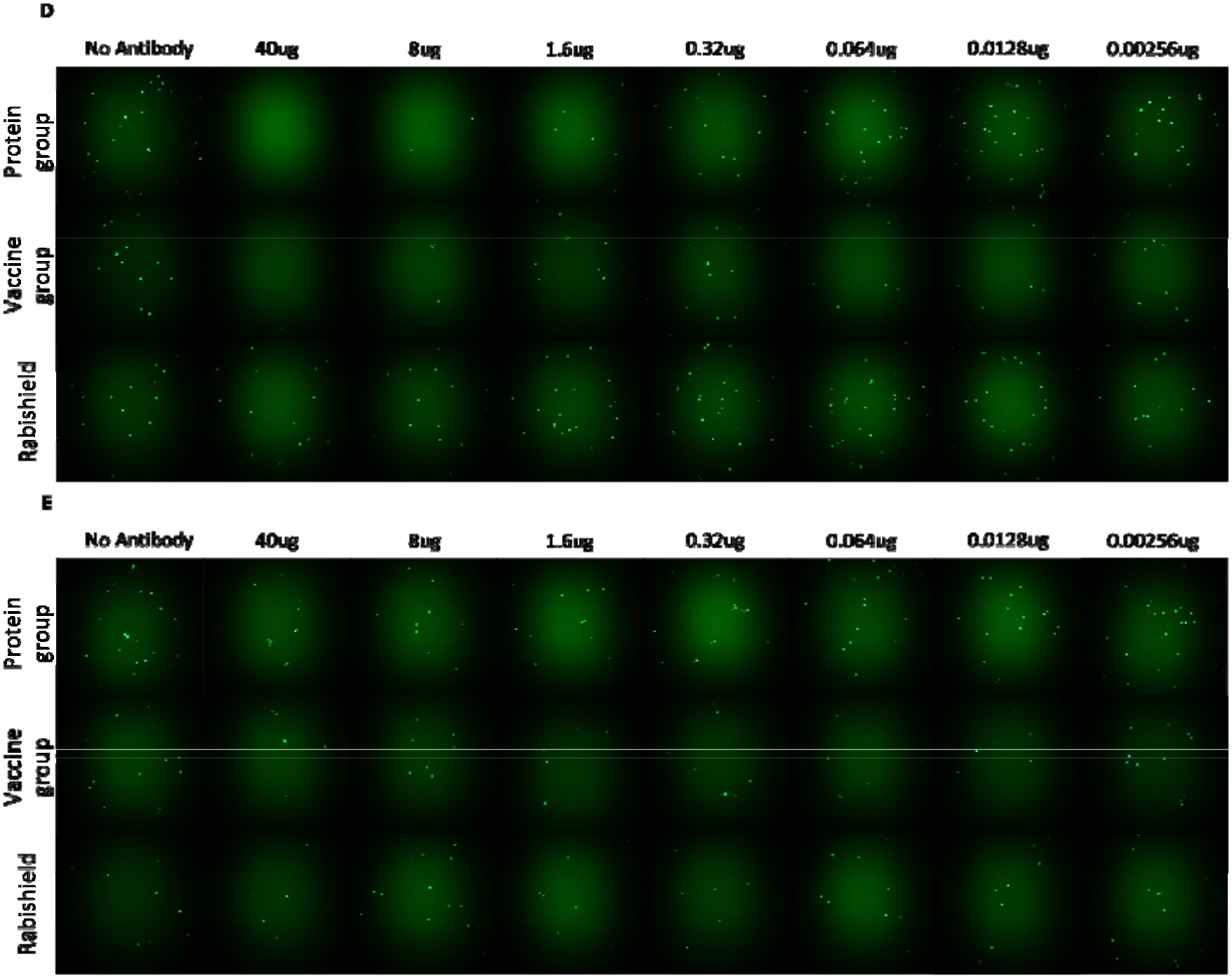
Antibody neutralization assay with different Rabies Pseudotyped virus. The Rabies glycoproteins of Pasteur virus (PV), Challenge Virus Standard 11 (CVS-11), Street Alabama Dufferin-9 (SRV-9), and European Bat Lyssavirus (EBLV) were expressed on the VSV-G-TFP backbone to produce the functional pseudotyped rabies virus. 1000 pseudoviruses per well were incubated with serially diluted IgY (vaccine and protein groups) and Rabishield® at 37 °C for 1 h and then added to a 48-well plate containing BHK-21 cells. After 24hrs, virus neutralization was observed under a fluorescent microscope. Each panel represents the following pseudovirus neutralization: A-CVS-11, B-SRV9, C-Pasteur virus, D-EBLV. A control experiment was performed with VSV (E).

### 3.11 Neutralisation-Based Antibody Binning Assay

The Rabishield® concentration was kept at its ND50 in all the experimental wells, and IgY (Protein and Vaccine groups) concentration was serially diluted. At the lowest IgY concentration, fluorescence remained comparable to the Rabishield-only control, indicating preserved neutralisation. As the IgY concentration increased, a dose-dependent decrease in fluorescence was observed, with the signal reaching almost 1% of the virus-only control at the highest concentration tested Figure 10. Because the combined Rabishield-IgY mixtures reduced fluorescence below the Rabishield-only signal, the two antibody preparations appear to act additively rather than competitively, which is consistent with binding to non-overlapping epitopes on the viral glycoprotein. It should be noted that the assay does not map epitopes directly, and that the intrinsic neutralizing activity of IgY alone also contributes to the observed reduction in fluorescence.

**Fig 10.**
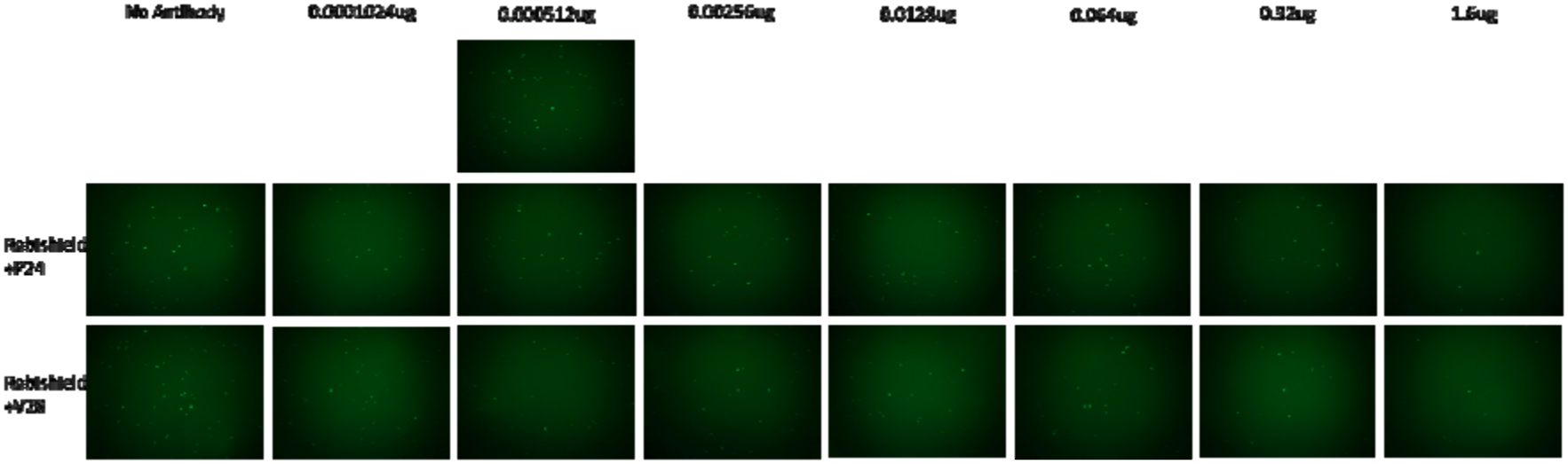
Neutralisation-Based Antibody Binning Assay. Rabies pseudotyped virus particles were pre-incubated with a constant concentration of Rabishield®. To this antibody-virus mixture, serial increasing concentrations of the test IgY antibody samples were added. The antibody-virus reaction mixture was incubated at 37 °C for 1 hour. The virus-antibody complexes were inoculated onto a monolayer of BHK-21 cells seeded in a 96-well culture plate. The plates were incubated overnight at 37 °C in a CO2 incubator. The cells were examined under a fluorescence microscope to evaluate the presence or absence of viral infection, quantified by reporter fluorescence expression.

## 4. Discussion

Rabies is still one of the most serious zoonotic viral illnesses in the world, killing roughly 60,000 people each year, especially in developing countries where access to post-exposure prophylaxis (PEP) is limited. A crucial part of PEP, particularly for category III exposures, is passive immunization with rabies virus-neutralizing antibodies. Conventional rabies immunoglobulins made from human or equine serum, however, are costly, scarce, and linked to safety issues such as hypersensitivity responses. As a result, efforts are being made to develop alternative antibody platforms that can generate neutralizing antibodies more effectively, less expensively, and on a larger scale. In this context, immunoglobulin Y (IgY) antibodies produced from egg yolks have drawn more interest as a potentially effective passive immunotherapy approach against viral illnesses, such as rabies. Compared to mammalian IgG, IgY antibodies have a number of benefits, such as low risk of cross-reactivity with mammalian complement or Fc receptors, high antibody output from eggs, and non-invasive antibody harvesting. (Capotă et al. 2025; Pereira et al. 2019)

In the present study, the rabies virus glycoprotein gene was successfully cloned into the pCAG expression vector and confirmed by restriction enzyme digestion. The observed fragment of approximately 1500 bp following *Eco*RI and HindIII digestion confirmed the correct insertion of the rabies glycoprotein gene into the plasmid construct. Rabies virus glycoprotein (G protein) is the primary surface antigen responsible for inducing virus-neutralizing antibodies and protective immunity, making it the most important antigenic determinant used in vaccine development and antibody generation studies. (Lastra et al. 2020)

The recombinant plasmid was successfully transformed into Escherichia coli DH5α, which allowed for effective plasmid propagation and the generation of enough plasmid DNA needed for subsequent transfection experiments. Polyethyleneimine (PEI)-mediated transient transfection was used to efficiently produce recombinant rabies glycoprotein. Because of its potent DNA-binding ability and propensity to promote cellular uptake of plasmid DNA, PEI is frequently employed as an affordable transfection reagent for mammalian cell expression systems. (Chavalparit et al., n.d) A DNA:PEI ratio of 1:5 produced the best transfection effectiveness among the studied combinations, according to transfection parameter optimization. Later on, western blot analysis confirmed the presence of recombinant glycoprotein in both the cell pellet and culture supernatant fractions, indicating successful expression and partial secretion of the protein. Recombinant expression of rabies glycoprotein in mammalian systems is known to enhance proper folding and glycosylation of the protein, thereby preserving conformational epitopes required for neutralizing antibody generation.

Recombinant glycoprotein was found in the culture supernatant at 24 hours after transfection, according to a time-course kinetic study of protein expression. Protein levels subsequently increased and reached peak concentrations before falling at later time points. Cell over-confluency, metabolic stress and decreased cell viability, which are common limitations of transient expression systems, may account for the drop in protein concentration observed after extended incubation. According to earlier research, transient mammalian expression usually reaches its optimum protein production 24 to 72 hours after transfection. Because of these findings, the optimal time point for protein harvesting in the present investigation was 48 h post-transfection. Prior to downstream applications like protein separation, immunization, or functional tests, ultrafiltration membranes enable effective protein concentration by selectively retaining proteins while permitting low-molecular-weight molecules and buffer components to pass through. Centrifugal ultrafiltration devices with a 30 kDa molecular weight cut-off membrane were used to further concentrate the recombinant glycoprotein from the large cultures. (Moore and Kery 2009)

Ammonium sulfate precipitation was used as a first purification method since the recombinant glycoprotein was secreted into serum free Opti-MEM medium, which has very little background protein. Proteins can be concentrated from diluted biological fluids using ammonium sulfate precipitation, a traditional protein purification technique based on differential solubility and the "salting-out" effect, whereby increasing ionic strength decreases protein solubility and encourages precipitation. (Wingfield 1998; “Ammonium Sulfate - an Overview | ScienceDirect Topics,” n.d.) Because it enables quick protein concentration while maintaining protein stability and biological activity, this method is still often employed in recombinant protein purification. The recombinant rabies glycoprotein was effectively recovered at about 40% ammonium sulfate saturation, as shown by stepwise precipitation experiments. On SDS-PAGE, a distinct protein band of about 50 kDa was seen, which corresponded to the expected molecular weight of the rabies glycoprotein. Proteins can be selectively recovered from complicated mixtures based on their solubility properties using fractional precipitation at specific ammonium sulfate concentrations. (Duong-Ly and Gabelli 2014) Dialysis is a popular desalting method for protein purification that keeps macromolecules like proteins inside the dialysis tube while allowing tiny molecules like salts to diffuse through a semipermeable membrane. Dialysis was then applied to the precipitated protein in order to eliminate excess ions and enable appropriate protein refolding. (“Dialysis in Protein Purification - Creative Proteomics,” n.d.). The elimination of ammonium sulfate through dialysis is especially crucial since elevated salt levels might affect protein stability and subsequent experiments (Wang et al. 2007).

Three groups each containing 6 birds: vaccine group, recombinant protein group, and negative control group were used in the immunization experiment. Due to their capacity to pass on high amounts of antibodies into egg yolks, chickens are widely acknowledged as effective hosts for antibody synthesis, enabling continuous antibody harvesting without invasive treatments. (Tabll et al. 2024) This technique is especially well-suited for large-scale antibody production since a single laying hen can produce huge amounts of antigen-specific IgY antibodies over a prolonged period of time.

Booster doses substantially increased antibody production in the present study, particularly after the second booster dose. Effective immunological stimulation and antibody maturation in response to repeated antigen exposure are indicated by the steady rise in IgY concentration seen over the course of subsequent sampling days. Similar patterns have been documented in earlier research showing that booster shots considerably increased antigen-specific IgY titres in egg yolks after laying hens were repeatedly immunized. (Meenatchisundaram et al. 2011) These results support the idea that frequent exposure to antigens encourages affinity maturation and the growth of antigen-specific B-cell populations within germinal centers, which eventually leads to the generation of high-affinity antibodies. (Doria-Rose and Joyce 2015; MacLean et al. 2025)

In the present study, the PEG-6000 precipitation method of extracting IgY antibodies from egg yolk was found to be effective and repeatable. Because PEG precipitation offers minimum protein denaturation, low cost, and excellent recovery efficiency, it is one of the most popular methods for purifying IgY. (Madera-Contreras et al. 2022) When compared to alternative extraction techniques, recent research has also shown that PEG-6000 extraction offers high IgY yield and purity. The structural integrity of the isolated antibodies was further verified by the SDS-PAGE analysis carried out in this investigation. The characteristic IgY heavy chain (∼65 kDa) and light chain (∼25 kDa) were clearly visible under reducing conditions, whereas intact IgY of approximately 180 kDa was observed under non-reducing conditions.(TETİK and SAREYYÜPOĞLU 2024) The extraction procedure produced comparatively pure antibody preparations appropriate for further functional testing, as seen by the lack of notable contaminating bands.

The Rapid Fluorescent Focus Inhibition Test (RFFIT), regarded as the gold-standard assay for measuring rabies virus-neutralizing antibodies, was used to assess the extracted antibodies’ neutralizing ability. (Kostense et al. 2012; Nguyen et al. 2015) Previous studies have shown that anti-rabies IgY antibodies produced in immunized chickens may neutralize rabies virus infection in animal models and in vitro, indicating their potential utility as a substitute for traditional rabies immunoglobulin. Additionally, depending on the purification method and antibody concentration, recent studies assessing egg-derived rabies immunoglobulin have shown RFFIT neutralizing capabilities ranging from roughly 1–17 IU/mL.(Kerdput et al. 2025) The recombinant protein-immunized group in this study had a mean neutralizing titre of 2.07 ± 1.78 IU, which falls within the range reported for experimentally generated anti-rabies IgY preparations. For context, the World Health Organization adequacy threshold of 0.5 IU/mL refers to serum virus-neutralizing antibody levels following vaccination and is therefore not directly comparable to the specific activity of a purified antibody preparation. These results suggest that the recombinant glycoprotein employed in this investigation was able to produce neutralizing antibodies that were functionally active and similar to those reported in earlier studies on rabies IgY.

The pseudovirus neutralization assay was performed against four Rabies virus strains to capture the antigenic breadth of the humoral response rather than a single homologous titer. Using pseudoviruses that carry the glycoprotein of each strain in a consistent backbone allows neutralization to be compared across variants under the same experimental conditions, an approach that has shown strong correlation with live-virus neutralization across different variants. IgY recovered from egg yolk was obtained in large quantities at low cost and neutralized all of the pseudotypes tested. These data should be interpreted with the caveat that pseudoviruses model receptor binding and entry but not the full replication cycle, so titers indicate neutralizing potential rather than complete in vivo protection. Nonetheless, the multi-strain format strengthens the relevance of the assay for evaluating antibody breadth against divergent lyssavirus strains.

Overall, this work shows that recombinant rabies glycoprotein can be expressed, purified and used to elicit functional neutralizing IgY antibodies in chickens. Recombinant antigen-based immunization therefore appears to be an effective route to rabies-specific IgY antibodies, as indicated by the higher neutralizing activity recorded in the recombinant protein-immunized group.

In the present global healthcare landscape, immunoglobulin Y (IgY) antibodies harvested non-invasively from avian egg yolks represent an economical and highly scalable substitute for conventional mammalian immunoglobulins for therapeutic, agricultural, diagnostic, and veterinary applications. Unlike conventional antibody production, which typically depends on repeated blood collection from immunized mammals, IgY production relies on the natural deposition of antibodies into the yolk of eggs laid by immunized hens. This approach offers a practical alternative that is both cost-effective and ethically favorable, particularly where large volumes of antibodies are required.

The sustainability of IgY production is one of its most compelling advantages. A single laying hen can produce a continuous supply of antibodies throughout her productive life, with each egg yielding a measurable quantity of IgY. Because antibodies are harvested from eggs rather than through invasive bleeding protocols, animal welfare is substantially improved, and the stress, discomfort, and logistical burden associated with repeated serum collection are eliminated. This non-invasive method also simplifies husbandry and reduces the need for specialized animal handling facilities.

From an economic perspective, IgY production can markedly lower overall expenditures. Feed and housing costs for poultry are generally lower than those for mammals, and the scale of antibody recovery can be increased simply by expanding the laying flock. The resulting antibodies can be purified from yolk with established protocols and used in diagnostics, passive immunotherapy, veterinary medicine, and agricultural applications such as pathogen detection and feed additives. Together, these features position IgY as a sustainable, scalable, and ethically responsible antibody platform suited to the growing demand for affordable immunoreagents worldwide.

## Acknowledgement

The authors gratefully acknowledge the technical assistance, laboratory facilities, and infrastructural support rendered by the Indian Institute of Science Education and Research (IISER), Bhopal, for carrying out this work. We also thank the authorities and research facilities at Maharashtra Animal and Fishery Sciences University (MAFSU), Nagpur, for their institutional support.

